# Exploring the limits of C18 particle size for enhancing chromatographic performance and proteome coverage in single-cell proteomics

**DOI:** 10.64898/2026.12.22.776126

**Authors:** Ivo A. Hendriks, Sara C. Buch-Larsen, Jesper V. Olsen

## Abstract

Analytical liquid chromatography (LC) columns influence sensitivity in low-input and single-cell proteomics. We compared chromatographic separation, proteome coverage, and quantitative precision across four 20 cm C18 column configurations. We tested commercial columns packed with 1.9, 1.5, or 1.35 µm beads and in-house columns packed with 1.9 µm beads, with an internal diameter of 50 µm except for the 1.35 µm columns (75 µm). We used optimized nanoflow LC gradients on a Vanquish Neo UHPLC coupled to an Orbitrap Astral Zoom mass spectrometer. At 72 samples per day (SPD), we analyzed 250 pg of HeLa digest using two narrow-window data-independent acquisition methods (four columns per configuration, six injections per column per method, 192 runs). With the more sensitive method, we identified ∼6,700 to ∼7,000 protein-coding genes per injection. Compared with 1.9 µm columns, 1.5 µm columns yielded 26% narrower peaks, ∼200 more proteins, and ∼4,000 more peptide precursors. Quantitative precision remained comparable despite sampling at ∼2 MS2 cycles per full width at half maximum. We analyzed 156 single A549 cells at ∼60 SPD using three in-house columns per bead size (1.9 and 1.5 µm), and identified a median of 5,764 proteins per cell without match-between-runs (MBR), and 7,144 with MBR among single cells. The 1.5 µm columns moderately improved depth and data completeness. Without MBR, we detected 5,840 proteins in at least half the cells, covering 53% of bulk A549 proteome. Of 768 transcription factors identified in bulk, we detected 388 overall and a median of 205 per single cell.

## INTRODUCTION

Advances in mass spectrometry (MS) now allow us to characterize proteomes from nanogram to picogram amounts of peptides, down to individual cells. In low-input and single-cell proteomics (SCP), minimizing sample loss is particularly important. Improvements in sample preparation workflows, including miniaturized processing formats and reduced surface exposure, have substantially decreased sample losses^1–6^. In parallel, advances in mass spectrometer design, ion transfer efficiency, and acquisition strategies have enhanced peptide identification rates from ever smaller sample amounts^7–12^. Efficient separation by C18 reversed-phase liquid chromatography (LC) reduces peptide co-elution and ion suppression, and increases the peptide concentration at the emitter.

While longer columns and gradients can increase peak capacity and improve peptide separation, smaller particles can also improve separation efficiency, although often at the expense of higher operating pressure^13–16^. In low-input proteomics, reducing LC flow-rates and column internal diameters is the main route to higher sensitivity. Lower flow-rates can enhance electrospray ionization efficiency, while smaller column diameters can reduce chromatographic dilution and increase peptide concentrations at the emitter^17–20^. More recently, dedicated low-nanoflow configurations have been shown to retain high sensitivity on short gradients, and together with multi-column setups this has enabled label-free low-input analyses at up to 288 samples per day^21, 22^.

Particle size, morphology, pore structure, and surface chemistry influence chromatographic separation efficiency and peptide selectivity^23^. Furthermore, column packing quality can affect peak broadening, backpressure, and reproducibility^24, 25^. However, improved chromatographic separation does not necessarily translate directly into increased proteome coverage, particularly with modern high-speed MS instrumentation. For example, nonporous C18 particles were recently shown to provide comparable or improved chromatographic separation relative to porous particles, with similar numbers of precursor and protein identifications from 20 ng of digest using data-independent acquisition (DIA)^26^. A systematic comparison of sub-2 µm C18 and C8 materials and column lengths of 40–140 mm likewise revealed nearly identical numbers of peptide precursor and protein identifications from 200 ng digests under high-speed DIA^27^. However, neither study directly compared stationary phases at single-cell loads. Whether bead type affects identification rates and quantitative precision at single-cell input, where far fewer ions are available per peptide, remains unclear. Narrower peaks also pose a challenge for DIA. At a fixed cycle time, fewer scans fall within each peak. A common recommendation for reliable quantification is 8-10 points across the base of a peak, or roughly three to four per full width at half maximum^28, 29^. Recent DIA studies suggest that this can be relaxed for protein-level quantification^30, 31^, although sampling each peak with fewer scans has also been reported to raise the lowest abundance at which a peptide can still be quantified reliably^32^. With sub-2 µm particles and short gradients, peak widths approach the cycle time of even the fastest scanning MS instruments, so that a gain in separation could come at the cost of quantitative precision, in particular for low-abundance peptides whose signal is already limited.

Although commercial analytical columns are widely available, many laboratories still pack their own columns, which offers greater flexibility in column dimensions, stationary phase materials, and packing configurations, as well as lower costs^24, 25, 33^. A drawback of this is that successful packing of nanobore columns with sub-2 µm particles requires technical skills and experience, and performance can vary between columns. If only one column of each type is tested, this variation is difficult to distinguish from an effect of bead type.

Here, we compare three C18 bead types for low-input proteomics on an Orbitrap Astral Zoom mass spectrometer: 1.9 µm ReproSil-Pur 120 C18-AQ, 1.5 µm ReproSil Saphir 100 C18, and 1.35 µm Exsil Mono 100 C18. The three materials differ not only in particle size but also in pore size, surface area, and carbon load. We analyzed 250 pg of HeLa digest at 72 samples per day using two narrow-window DIA (nDIA) methods, where one method was optimized for sensitivity by focusing on a narrower mass range with longer injection times, whereas the other one was a faster scanning method for increasing peptide depth by covering a wider mass range. We tested commercial columns packed with each of the three materials, as well as in-house packed 1.9 µm columns. All columns had an internal diameter of 50 µm, except for the Exsil Mono columns (75 µm). Each configuration was represented by four individual columns. We compared peak width, peak capacity, identifications and quantitative precision. We then tested in-house packed 1.9 µm and 1.5 µm columns on single A549 cells and compared the resulting coverage with a published bulk A549 proteome^34^.

With our sensitive nDIA method, the 1.5 µm columns gave 26% narrower peaks than the commercial 1.9 µm columns at 250 pg, with similar quantitative precision. The gain in protein identifications was moderate, at ∼3% both for 250 pg of HeLa digest and for single A549 cells. At 60 samples per day, the in-house packed 1.5 µm columns yielded a median of ∼5,900 proteins per A549 cell without matching between runs (MBR) and ∼7,200 with MBR. Several low-abundance regulatory proteins reached a detection frequency of 50% without MBR in our study but fell below this threshold in earlier A549 studies.

## METHODS

### Cell lines and cell culture

HeLa cells (CCL-2, female) and A549 cells (CCL-185, male) were acquired via the American Type Culture Collection. All cells were cultured at 37 °C and 5% CO2 in Dulbecco’s Modified Eagle’s Medium (Invitrogen) supplemented with 10% fetal bovine serum and a penicillin/streptomycin mixture (100 U/mL; Gibco). All cells were routinely tested for mycoplasma. Cells were not routinely authenticated.

### Preparation of HeLa reference proteome digest

A previously prepared HeLa reference proteome digest, routinely used for mass spectrometry quality control and platform benchmarking, was used for the experiments in Figures 1 and 2. Briefly, HeLa cells were washed twice with PBS, harvested by scraping, and lysed in 6 M guanidine-HCl, 100 mM Tris-HCl, pH 8.0, supplemented with 5 mM TCEP and 10 mM CAA for concomitant reduction and alkylation. Lysates were heated to 99 °C for 10 min while shaking, followed by probe sonication for 2 min using alternating 1 s pulses at 50% amplitude. Protein concentrations were determined using a Bradford assay. Proteins were digested in solution using Lys-C at a 1:100 enzyme-to-protein (w/w) ratio for 1 h at 25 °C. Subsequently, lysates were diluted to approximately 2 M guanidine-HCl using 25 mM Tris-HCl, pH 8.5, and further digested using trypsin at a 1:100 enzyme-to-protein (w/w) ratio overnight at 37 °C. Digestion was terminated by acidification with trifluoroacetic acid (TFA) to approximately pH 2, followed by peptide desalting using C18 Sep-Pak cartridges. Peptides were dried to completion using lyophilization, and dissolved to a final concentration of 25 ng/µL in 0.1% FA, and stored at −20 °C. For LC-MS analysis, peptides were diluted 100-fold in 0.1% FA to 250 pg/µL, containing n-dodecyl β-D-maltoside (DDM) at a concentration of 0.005% (50 ng/µL).

**Figure 1.**
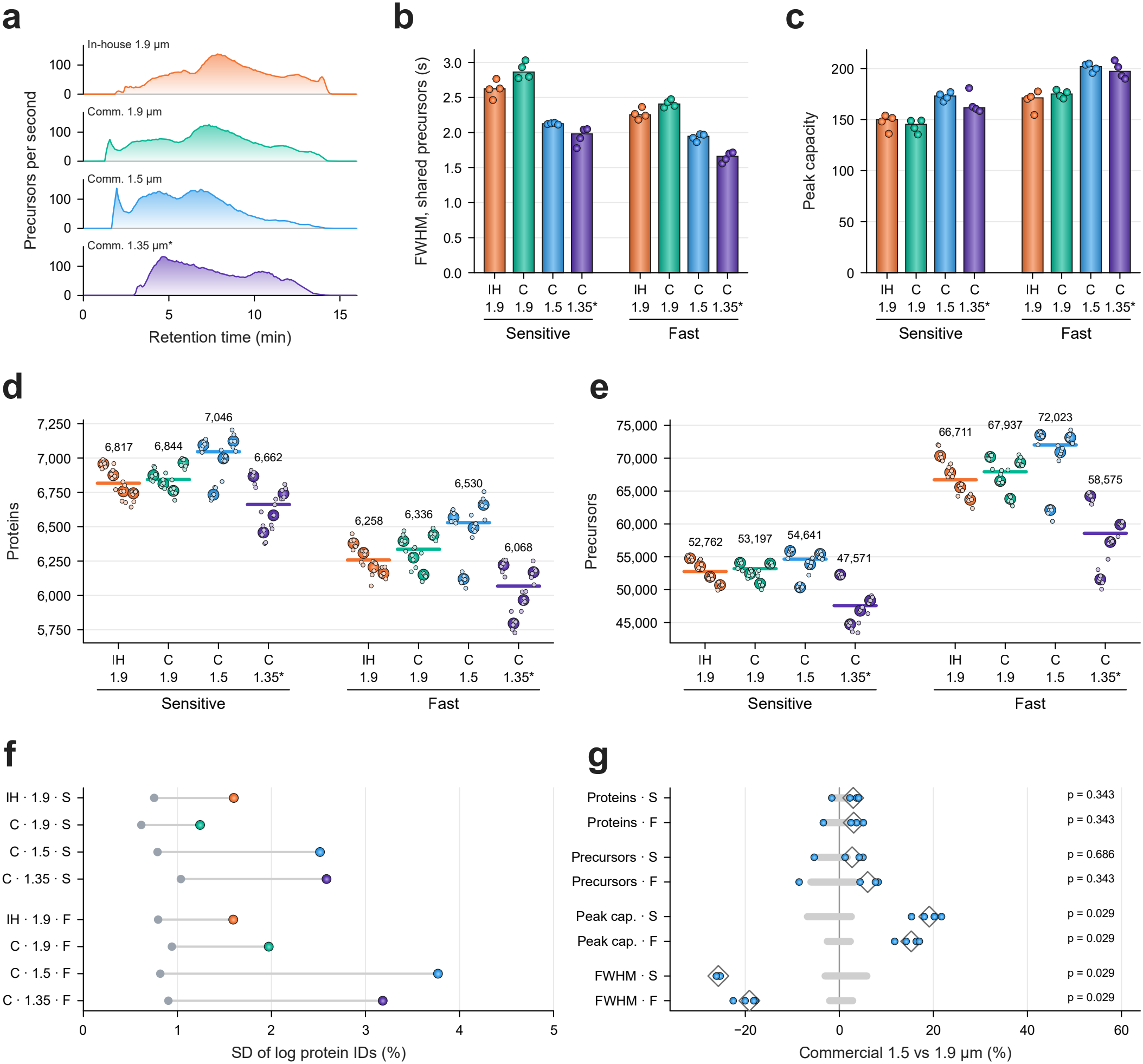
Smaller beads sharpen chromatographic separation while maintaining deep proteome coverage from 250 pg of HeLa digest. (A) Number of precursors identified per second of retention time using the sensitive method, calculated in 6 s intervals and averaged over all 24 runs of each column configuration. Four configurations were evaluated: in-house packed 1.9 µm (“IH”), commercial (“C”) 1.9 µm, commercial 1.5 µm, and commercial 1.35 µm beads, the latter with 75 µm internal diameter (asterisk). For each configuration, four physical columns were analyzed with two DIA methods and six injections per column and method (192 runs in total). (B) Median FWHM of precursors identified on all 16 columns within each method. Dots represent individual columns (median of n = 6 injections), bars represent the median of n = 4 columns. The sensitive method used 425–625 m/z, 4 Th windows and a 17.5 ms injection time. The fast method used 350–850 m/z, 2 Th windows and a 2 ms injection time. (C) As **B**, but showing the peak capacity, calculated as the retention time window containing the central 96% of identifications, divided by 1.7 times the median full width at half maximum (FWHM). (D) Number of protein-coding genes identified per injection (small dots) and per column (large dots, median of n = 6 injections). Lines represent the median of n = 4 columns. Data analysis using DIA-NN (v2.7.0) without matching-between-runs. (E) As **D**, but for precursors. (F) Standard deviation of the log-transformed number of protein-coding genes between injections on the same column (gray) and between columns of the same configuration (color). (G) Relative difference between commercial 1.5 µm and commercial 1.9 µm columns for each metric and method, expressed as percentage of the median of the 1.9 µm columns. Dots represent individual 1.5 µm columns, diamonds represent their median, and gray bars the range of the 1.9 µm columns. P values were derived from exact two-sided Wilcoxon rank-sum tests on column-level values (n = 4 versus n = 4 columns, for which P = 0.029 is the lowest attainable value), and were not adjusted for multiple comparisons. “S”; sensitive method, “F”; fast method.

**Figure 2.**
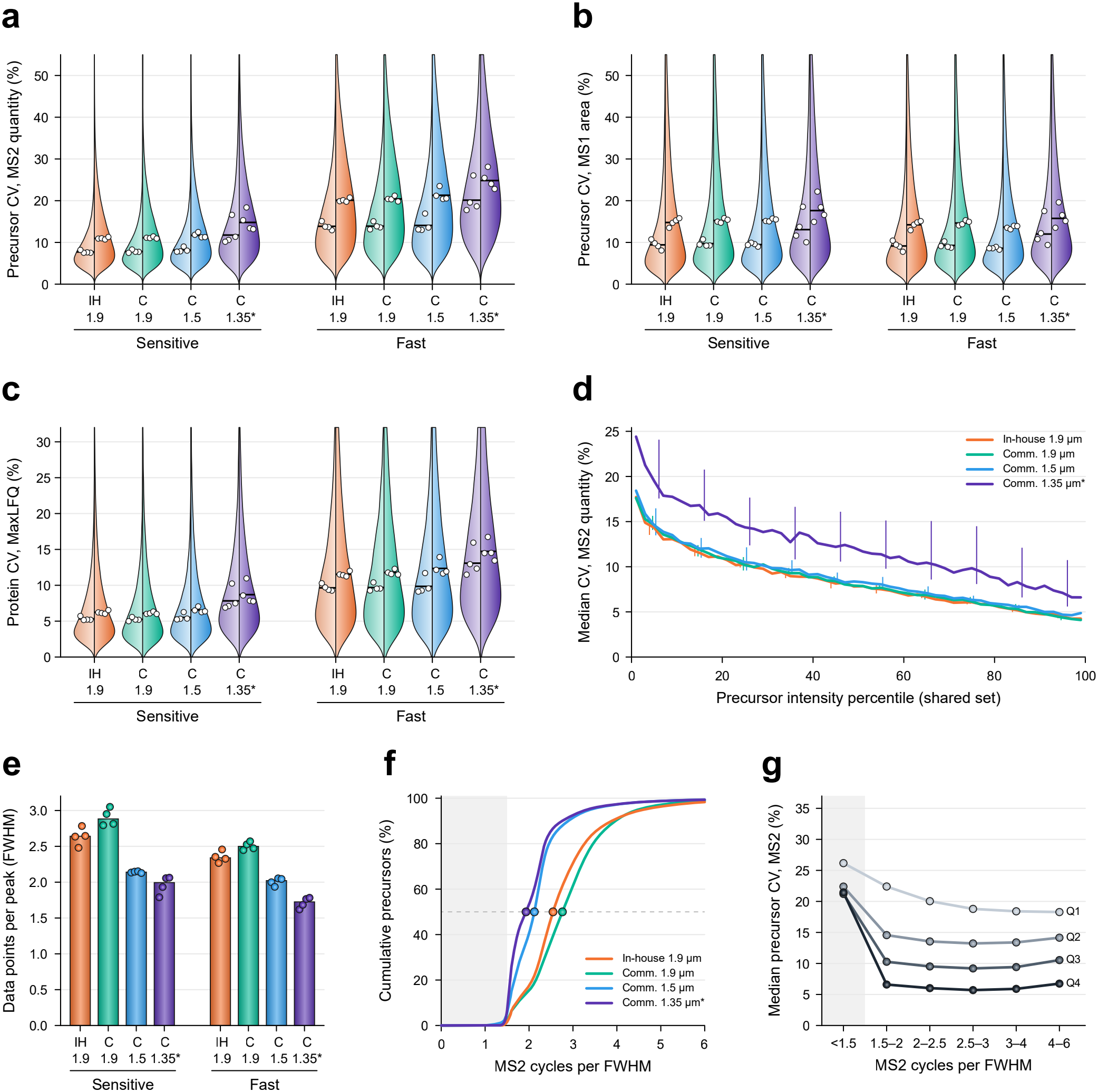
The 1.5 µm and 1.9 µm columns give similar quantitative precision. (A) Distribution of precursor coefficients of variation (CV) at the MS2 level, calculated across n = 6 injections on the same column, for each column configuration and DIA method. The left half of each violin shows precursors quantified at both MS levels in all injections on all 16 columns for that method. The right half shows precursors quantified in all six injections on the individual column at the indicated MS level. Lines represent medians, dots represent individual columns (n = 4 per configuration). “IH”; in-house column, “C”; commercial column. (B) As **A**, but at the MS1 level. (C) As **A**, but for protein-coding genes. (D) Median precursor CV at the MS2 level as a function of precursor intensity, for each column configuration, based on the sensitive method. Lines represent the mean of n = 4 columns, thin bars represent the range of the columns. (E) Number of data points per full width at half maximum (FWHM), calculated per column from the median FWHM of precursors identified on all 16 columns and the cycle time of the method. Dots represent individual columns, bars represent the median of n = 4 columns. (F) Cumulative distribution of the number of MS2 cycles per FWHM across all precursor measurements, for each column configuration, based on the sensitive method. (G) Median precursor CV at the MS2 level as a function of the number of MS2 cycles per FWHM, stratified by within-column precursor intensity quartile (“Q1”; lowest, “Q4”; highest). Data from the 50 µm ID columns using the sensitive method.

### Single cell isolation and digestion

A549 cells were washed twice with PBS, and detached from the dish using Trypsin-EDTA (Gibco), which was quenched with a small volume of cell culture medium. Cells were pelleted by centrifugation in a swing-out centrifuge at 500*g* for 2 min, and washed twice with PBS. Cells were diluted to ∼200 cells/μL using PBS, and kept on ice until single-cell sorting. A CellenOne (Cellenion) automated single-cell isolation platform was used to dispense ∼375 nL of ice-cold master mix into each well of LoBind 96-well plates (Eppendorf), by dispensing 1000 drops using a PDC M Piezo Dispensing Capillary (Cellenion) which has an average drop volume of ∼375 pL. Master mix contained 30 mM triethylammonium bicarbonate (TEAB) pH 8.5, 0.025% n-dodecyl β-D-maltoside (DDM), 10 ng/µL Trypsin Gold (Promega; Mass Spectrometry Grade), 5 ng/µL Lys-C (Wako), and 250 µM dithiothreitol (DTT; Proteomics Grade). Mastermix was always kept on ice, and mixed well and centrifuged for 3 min at 14,000*g* just prior to drawing and dispensing. After dispensing of mastermix, the PDC was flushed three times, and used to draw cells. We used the CellenOne to measure cell diameter and dispense single A549 cells directly into wells containing master mix. We set the diameter gate to 20–40 µm. The cells included in the analysis measured 20–34 µm. Four wells per plate were configured to receive 20 cells to serve as a ‘carrier’. After sorting, we flushed the remaining cells from the PDC, rinsed it three more times, and dispensed a further 375 nL of master mix into each well. Samples were digested in the CellenOne for 1.5 h at 50 °C. Throughout digestion, the PDC dispensed small volumes of distilled water into each well to mix the contents and compensate for evaporation. After digestion, the CellenOne was used to cool down the plate to 20 °C for 20 min, during which dispensing of distilled water continued. At all stages of CellenOne sample preparation and depending on atmospheric conditions, the system automatically controlled relative air humidity to prevent either drying out of the wells, or condensation of liquid within the system. This ensured a final volume of ∼4 µL in each well, and following the digestion procedure the plates were briefly centrifuged at 250*g* to ensure all samples were similarly located at the bottom of the wells. Reactions were quenched and stabilized via addition of 1 µL of 1.5% formic acid, after which plates were stored at 4 °C for up to one week until MS analysis. Just prior to transferring the plates to the HPLC, plates were centrifuged for 2 min at 250*g*. In the HPLC, plates were kept at 7 °C.

### Liquid chromatography setup

All analytical LC columns were 20 cm long, fused-silica capillaries with a laser-pulled integrated emitter. In-house columns had an internal diameter (ID) of 50 µm, and were packed with either ReproSil-Pur 120 C18-AQ 1.9 µm beads or ReproSil Saphir 100 C18 1.5 µm beads (Dr. Maisch), using helium pressure to drive a magnetically stirred slurry of beads in methanol into the capillary. Commercial NanoFusion columns were provided by Dr. Maisch, and were packed with the same two bead materials in the same dimensions, i.e. ReproSil-Pur 120 C18-AQ 1.9 µm (200 × 0.050 mm; Part Number: R119.AQ.PT200.050.04) and ReproSil Saphir 100 C18 1.5 µm (200 × 0.050 mm; Part Number: RA115.9E.PT200.050.04), or with Exsil Mono 100 C18 1.35 µm beads in a 75 µm ID (200 × 0.075 mm; Part Number: 6136973.PT200.075.04). For the comparison at 250 pg, four individual columns were analyzed for each of four configurations (in-house 1.9 µm, commercial 1.9 µm, commercial 1.5 µm, and commercial 1.35 µm), and for single-cell analysis, three individual in-house packed columns were analyzed for each bead size (1.9 µm and 1.5 µm). On-line reversed-phase liquid chromatography to separate peptides was performed using a Vanquish™ Neo UHPLC System (Thermo Scientific), in direct injection mode unless otherwise specified. For 250 pg samples, in-house packed columns were heated to 30 °C, and commercial columns to 55–60 °C, using a column oven (Sonation), with the main goal to achieve a tolerable backpressure (<1,400 bar) during the start of the analytical gradient. For single cells, in-house columns packed with 1.9 µm and 1.5 µm beads were heated to 30 °C and 60 °C, respectively. Peptides were eluted from the column using a gradient of Buffer A (0.1% formic acid) and Buffer B (80% ACN in 0.1% FA). Throughput was 72 SPD for 250 pg of HeLa digest and ∼60 SPD for single A549 cells. Loading 4.0 µL (sort #2) or 5.5 µL (sort #4) for single cells took longer than loading 1 µL for the HeLa digest. Pre– and post-run column equilibration was disabled, additional volume of buffer following sample load was set to 0.75 µL, and all loading and equilibration was performed at 1,200 bar. All samples were analyzed using a 15-min method. For in-house and commercial 1.9 µm columns, the gradient was started at 500 nL/min (∼1,000 bar) with 10 %B. Linearly over 1 min, flow rate was reduced to 125 nL/min while increasing to 23 %B, resulting in a stabilized pressure of ∼250 bar after 2 min and synchronized with the start of peptide elution. Subsequently, the gradient was increased over 4.75 min to 31 %B, over 2.25 min to 39 %B, and over 1 min to 47 %B, which signified the end of the recorded gradient due to a column delay of ∼6 min at 125 nL/min flow. Next, the gradient was increased over 4.75 min to 95 %B, after which flow rate was linearly increased to 500 nL/min over 0.25 min, and kept there for 1 min. The last ∼6 min of the LC gradient volume eventually passed through and washed the column, but were not recorded by the MS. For commercial 1.5 µm columns, the same gradient was used, except that flow rate at the start and at the end of the method was 400 nL/min. For commercial 1.35 µm columns, flow rate was 400 nL/min at the start and at the end of the method and 250 nL/min during the gradient, to account for their larger ID, and the gradient was increased from 10 %B to 21 %B over 1 min, and to 30 %B over 4.75 min, with all later steps as described above. Single cells on in-house 1.9 µm columns were analyzed with the same method as 250 pg samples, whereas for in-house 1.5 µm columns all gradient steps up to 47 %B were lowered by 3 %B (i.e. 7, 20, 28, 36, and 44 %B).

### Mass spectrometric analysis

All samples were analyzed using Orbitrap Astral Zoom mass spectrometers (Thermo Scientific), with 250 pg samples and single cells acquired on two different instruments. Electrospray ionization (ESI) was achieved using a Thermo Scientific^TM^ Nanospray Flex^TM^ Ion Source. Spray voltage was set to 2 kV, capillary temperature to 275°C, and RF lens level to 50% or 40% for 250 pg and SCP runs, respectively. All full precursor (MS1) scans were acquired using the Orbitrap™ mass analyzer, while all tandem fragment (MS2 / DIA) scans were acquired in parallel using the Astral™ mass analyzer. Orbitrap lock mass correction was performed at run start using EASY-IC™. Expected peak width was set to 10 s. Full scan range was set to 425-625 m/z (“Sensitive” method) or 350-850 m/z (“Fast” method), MS1 resolution to 240,000, MS1 AGC target to “500” (5,000,000 charges), and MS1 maximum injection time was limited to 25 ms. DIA scans were executed across the same range, using 50 isolation windows of 4 m/z (“Sensitive”) or 250 isolation windows of 2 m/z (“Fast”) without overlap, DIA maximum injection time of 17.5 ms (“Sensitive”) or 2 ms (“Fast”), and fragmentation was performed using HCD with normalized collision energy of 25. DIA fragment scan range was set to 150-1,500 m/z, DIA AGC target to “200” (20,000 charges). Loop control was set to “Time”, with a setting of 0.6 sec, resulting in a DIA scan cycle time of ∼1 sec with a full scan injected every 0.6 sec. Pre-accumulation was enabled, and the mass spectrometer was operated in Low Input mode.

### MS data analysis

All MS data files were analyzed with DIA-NN v2.7.0 Academia^35^. We converted RAW files to DIA format before searching. To generate predicted libraries, we used the human UniProt reference proteome database including isoforms (105,529 entries, downloaded November 13, 2024). We grouped proteins by gene name to avoid counting isoforms separately. We included peptides of 6–60 amino acids with precursor charges of 2–4. Predicted spectral libraries covered a precursor m/z range of 300–1,000 and a fragment m/z range of 100–2,000 for HeLa lysate searches, 425–625 and 150–1,500 for single-cell searches, and 400–800 and 150–2,000 for re-analysis of published single-cell data. For the HeLa digest, we searched both DIA methods together and restricted the search to precursor m/z 350–850 and fragment m/z 150–1,500. We allowed one missed tryptic cleavage for the HeLa digest and up to two for single cells. N-terminal methionine excision was allowed for all searches, and cysteine carbamidomethylation was only used for HeLa lysate searches. No variable modifications were considered. For the HeLa digest, we report results without matching between runs (MBR). For A549 cells, we compared three searches. We searched without MBR, with MBR among single cells, and with MBR among single cells and 20-cell samples. For match-between-run library generation, the default “IDs, RT & IM profiling” was used. Mass accuracies were set to 10 ppm (MS2) and 2 ppm (MS1) with a scan window of 5 for HeLa lysate searches, and to 6 ppm (MS2) and 2 ppm (MS1) with a scan window of 6 for single-cell searches. Quantification strategy was set to “Legacy” for HeLa lysate searches, and kept at the default QuantUMS (precision) for all other searches. Default settings were used otherwise, including protein-group inference via unique gene name. Reports were exported at a run-specific precursor false discovery rate (FDR) of 5% (“--qvalue 0.05”). All numbers and downstream analyses reported here were restricted to precursors with a run-specific q-value ≤ 1%, and where applicable to a protein-group q-value ≤ 1%. Blank injections were searched separately from all samples using the settings for single-cell searches, and results prior to MBR (first pass) were used.

### Comparison to other MS studies

We compared our results with two published single-cell proteomics datasets for A549 cells^11, 36^. For Bubis et al.^11^, RAW files were downloaded from PRIDE (PXD049412) and re-analyzed with DIA-NN v2.7.0 using the same settings as for our single-cell data, except for a predicted spectral library matching their acquisition (precursor m/z 400–800, fragment m/z 150–2,000) and the mass accuracies given below. We searched the two A549 datasets separately, with MBR restricted to each dataset. The 2023 set comprised 66 cells acquired in November 2023, and the 2024 set comprised 20 cells acquired in June 2024. Mass accuracies and scan window were first determined on a random subset of 10 files using the automatic optimization in DIA-NN, and subsequently fixed (MS2 at 9 ppm, scan window at 6, and MS1 at 4 ppm for the 2023 set or 2 ppm for the 2024 set). Numbers of proteins without MBR were taken from the first-pass results of the same searches. For Wang et al.^36^, RAW files could not be retrieved, and the DIA-NN v1.8.1 output tables deposited by the authors were used as provided, for searches without and with MBR, with the latter including other cell lines. For all datasets, the number of proteins per cell corresponds to the number of protein-coding genes reported by DIA-NN for that run. For comparisons of protein identity across studies, we required gene-specific evidence in at least 50% of the cells in a given study without MBR. For Bubis et al., we used the 2024 set. We scored detection in our data from the DIA-NN unique gene matrix. For the earlier studies, we required at least one proteotypic precursor assigned to a single-gene group in the precursor matrix. Protein abundances in bulk A549 cells were derived from a previously published deep proteome^34^, using iBAQ values of proteins identified by MS/MS, and A549 RNA-seq data was obtained from the Cell Model Passports^37^, considering genes with at least 1 transcript per million as expressed. Datasets were aligned via gene names, after updating outdated gene names in the bulk proteome via their UniProt IDs to those in the FASTA file used here. Single HeLa cell data from our previous study^6^ was used as originally processed with DIA-NN v1.9.2 (PXD070599).

### Quantification and statistical analysis

For the comparison at 250 pg, four individual columns were analyzed per column configuration, with six replicate injections per column and DIA method (192 runs). The two A549 sorts contributed 184 single-cell wells. We excluded 28 wells after reviewing the CellenOne images for co-isolations and other ambiguous events. The remaining 156 cells were distributed across three columns per bead size, with 74 cells on the 1.9 µm columns and 82 on the 1.5 µm columns. Both sorts were represented on each column. The individual column was considered the unit of replication, with injections and cells nested within columns. Differences between column types were evaluated on column-level values using exact two-sided Wilcoxon rank-sum tests, without adjustment for multiple comparisons. For each column type, we took the median of the log-transformed column values. We back-transformed the difference between medians and expressed it as a percentage relative to the 1.9 µm columns. With four versus four or three versus three columns, the lowest attainable P values are 0.029 and 0.1, respectively, and effect sizes are therefore reported alongside all P values.

### Identification and chromatographic metrics

Numbers of precursors and proteins per run were taken from the DIA-NN statistics output, with proteins counted as protein-coding genes. We required gene-specific precursor evidence for analyses of data completeness, cumulative coverage, overlap between bead sizes and studies, and comparisons with the bulk proteome and transcriptome. We applied the same criterion to protein complexes, transcription factors and pathways. We used the full width at half maximum (FWHM) reported by DIA-NN. For each HeLa injection, we calculated the median FWHM of precursors identified in at least four of six injections on each of the 16 columns with the same DIA method. For each single cell, we used the median FWHM of all precursors identified in that cell. Peak capacity was calculated as the retention time window containing the central 96% of identifications, divided by 1.7 times the median FWHM. To estimate the number of MS2 cycles per FWHM, we divided the FWHM by the median cycle time across the 96 runs acquired with each DIA method. For MS1, we used the 0.6 s interval between full scans. We calculated peak capacity and sampling density per injection and report the median across the six injections on each column.

### Quantitative precision and simulations

For each column and DIA method, we calculated the coefficient of variation (CV) as the standard deviation divided by the mean across six injections. We used untransformed quantities and included only precursors or proteins quantified in all six injections. Precursor CVs were based on normalized precursor quantities for MS2 and on peak areas normalized to the run median for MS1. Protein CVs were based on MaxLFQ quantities derived from gene-specific precursors. We compared each column’s complete set with the subset quantified on all 16 columns. For the shared precursor set, we required complete measurements at both MS1 and MS2. For the sampling analysis, we considered each 50 µm ID column separately. We divided precursors quantified in all six injections into quartiles based on their mean MS2 quantity. We then grouped precursors by the number of cycles per FWHM, including the lower bound of each interval and excluding the upper bound. We simulated Gaussian and tailing peaks, using an exponentially modified Gaussian for the latter. At each sampling density, we sampled the profile once per cycle with 1,500 random offsets relative to the apex. We estimated peak area by summing the sampled intensities and peak height from the highest intensity. We next simulated Gaussian peaks with Poisson counting noise, using 4,000 random offsets per sampling density. For each intensity quartile, we took the median of the CVs shown in Figure 2G at ≥1.5 MS2 cycles per FWHM. We used 1/CV^2^, with the CV expressed as a fraction, as the expected number of ions per peak.

### Single-cell analyses

For each outcome, we fitted an ordinary least squares model to the log-transformed values for individual cells. The model included a separate coefficient for each physical column and adjusted for sort batch and cell diameter measured by the CellenOne. We compared the column coefficients between bead sizes. For the comparison without diameter adjustment, we calculated the median for each sort on each column and took the geometric mean of the two medians. For each protein group in each A549 cell, we summed the three largest precursor MS1 peak areas (Top3). We then took the median across cells with a measured value. Detection frequencies and abundance ranks in Figure 4F–G refer to protein groups. For the published HeLa data, we ranked protein groups using the median Top3 sums of normalized precursor quantities (MS2) from the deposited precursor matrix. As a check, we also ranked A549 proteins using MS2 precursor quantities. The two A549 rankings agreed closely for the markers shown (Spearman ρ = 0.996). For each bead size, we randomized the order of cells 50 times and recorded the cumulative number of proteins after adding successive cells. Coverage of protein complexes was calculated per cell as the fraction of subunits detected, and summarized per complex as the median across cells. We estimated carryover separately for each column. We divided the identified signal (DIA-NN Total.Quantity) in the blank following a 20-cell sample by the mean signal of the 20-cell samples on that column. For precursor overlap, we applied a run-specific q-value cutoff of 1% to the blanks and omitted the protein-group filter. We grouped precursors into deciles by their mean quantity in 20-cell samples on the same column and calculated the fraction detected in the blank for each decile.

### Functional analyses

Subunits of protein complexes were derived from the Complex Portal^38^, transcription factors from the corresponding protein class in the Human Protein Atlas^39^, and NRF2 target genes from the literature^40, 41^. Proteins were annotated with Reactome pathways (release 98) via gene names^42^. For the visualization in Figure 5A, we assigned each protein to the smallest top-level Reactome class containing it, excluding “Disease”. We combined classes with fewer than 90 proteins into “Other pathways” and included proteins annotated only to “Disease” in this group. Proteins without a Reactome annotation were shown separately. We drew the map as a Voronoi tessellation with one tile of approximately equal area per protein. For Figure 5B, we retained overlapping class memberships and included classes with at least 100 bulk proteins, excluding “Disease”. For Figure 5C, we asked which pathways were enriched or depleted among proteins that reached the 50% detection threshold only in our study. Of the 4,189 Reactome-annotated proteins that reached this threshold in our data, 1,449 met it only in our study. We tested all 889 pathways containing 15–600 of the 4,189 proteins. We used one-sided hypergeometric tests and applied the Benjamini–Hochberg correction separately for enrichment and depletion. For display, we omitted 21 top-level pathways and 137 pathways whose genes were all annotated to “Disease”. We ranked the remaining significant pathways by P value in each direction and selected up to ten enriched and five depleted pathways. For each pair of pathways, we divided the number of shared proteins by the size of the smaller set. We skipped a pathway if this overlap was at least 50% with any pathway already selected in the same direction.

### Software and use of artificial intelligence

Data analysis and visualization were performed in Python v3.13, using pandas v3.0, NumPy v2.5, SciPy v1.18, statsmodels v0.15, and Matplotlib v3.11. Analysis scripts were written with the assistance of agentic artificial intelligence (AI) models; Claude Fable 5.2 and Claude Opus 5.5 (Anthropic), and ChatGPT Astra 6.3 (OpenAI). Agentic AI worked with the DIA-NN output tables and the metadata described above. The authors designed the analyses, reviewed the numerical results and figures at each stage, and interpreted the findings. The authors executed the Python scripts, which generated underlying plots from the DIA-NN data and simulations described above. The authors manually validated and polished all visualizations using Adobe Illustrator (Creative Suite 6).

## RESULTS AND DISCUSSION

### Smaller beads deliver sharper peaks and higher peak capacity at 250 pg

To investigate how C18 bead type in nanobore analytical LC columns affects low-input proteomics, we analyzed 250 pg of HeLa digest, roughly the peptide content of a single HeLa cell^43, 44^, at 72 samples per day (SPD) on four column configurations: commercial columns packed with 1.9 µm, 1.5 µm, or 1.35 µm beads, and in-house packed 1.9 µm columns. To capture column-to-column variability, each configuration was represented by four different physical columns, and on every column we acquired six injections with each of two data-independent acquisition (DIA) methods. The first is our ultra-sensitive narrow-window DIA method (425–625 m/z, 4 Th windows, 17.5 ms injection time; referred to as “sensitive” hereafter), which we previously established to maximize protein identifications from low inputs^6^, and the second is a faster method covering a wider precursor range (350–850 m/z, 2 Th windows, 2 ms injection time; “fast”). Both methods cycle through all DIA windows in ∼1 s, and the complete dataset comprises 192 LC-MS runs. We treated individual columns as replicates. For each configuration and method, we report the median of the four column values, each based on the median of six injections.

We started from our established 72 SPD method for 1.9 µm beads^6^, and adapted column temperature, initial flow rate, and elution flow rate only where required. Under these conditions, peptides eluted over 9 to 12 min in all configurations (Figure 1A). The elution window was most compact on the 1.35 µm columns (∼9 min, against ∼12 min on the commercial 1.9 µm columns), which have a 75 µm instead of a 50 µm internal diameter (ID) and were operated at a ∼2x higher flow rate. To compare peak widths on equal terms, we focused on precursors identified on all 16 columns of a method (∼29,000 for the sensitive and ∼32,000 for the fast method), and found that peak width consistently decreased with bead size (Figure 1B). With the sensitive method, the median full width at half maximum (FWHM) dropped from 2.86 s on the commercial 1.9 µm columns to 2.13 s on the 1.5 µm columns and 1.98 s on the 1.35 µm columns, corresponding to 26% and 31% sharper peaks, respectively. The fast method showed the same trend (2.41, 1.95, and 1.66 s). Every column packed with smaller beads produced narrower peaks than any of the 1.9 µm columns. For the commercial 1.5 µm versus 1.9 µm comparison, P = 0.029 with both DIA methods (Figure 1G). Peak widths on in-house packed and commercial 1.9 µm columns differed by at most ∼8%. We noted that the fast method reported narrower peaks than the sensitive method on the very same columns. For the most abundant quartile of precursors, peak widths measured with the two methods differed by only 7% to 9%. The difference was larger for less abundant precursors, suggesting that the fast method, with its 2 ms injection time, mainly detects the apex of these peaks (Supplementary Figure 1A-B). We therefore consider the sensitive method to be the more faithful readout of chromatographic peak width. In line with the sharper peaks, peak capacity increased by 19% on the 1.5 µm columns and by 11% on the 1.35 µm columns relative to the commercial 1.9 µm columns with the sensitive method (from 145 to 173 and 162, respectively), and by 15% and 13% with the fast method (Figure 1C). Remarkably, the 1.35 µm columns achieved this gain despite their more compact elution window.

### Deep proteome coverage of ∼7,000 proteins from 250 pg across all bead types

All four configurations delivered deep proteome coverage. On the commercial 1.9 µm columns, the sensitive method identified ∼6,850 protein-coding genes (referred to as proteins hereafter) from ∼53,000 precursors per injection, whereas the fast method identified ∼6,350 proteins from ∼68,000 precursors (Figure 1D-E, and Supplementary Figure 1C). As we observed previously^6^, using wider isolation windows and longer injection times over a narrower precursor range yielded fewer precursor identifications but more proteins at low input. In-house packed and commercial 1.9 µm columns were virtually indistinguishable, with medians within 1.2% for proteins and 1.8% for precursors, demonstrating that the workflow can readily be implemented with either. The 1.5 µm columns achieved the deepest coverage, with a median of 7,046 proteins using the sensitive method, an increase of 3.0% over the commercial 1.9 µm columns (P = 0.343). Precursor identifications increased by 2.7% with the sensitive method and by 6.0% with the fast method. Three of the four 1.5 µm columns identified more proteins than any 1.9 µm column with both methods. Interestingly, although all four 1.5 µm columns produced equally sharp peaks, the fourth identified fewer proteins than the others, indicating that factors beyond peak width contribute to the performance of an individual column (see Discussion). The 1.35 µm columns, which produced the sharpest peaks of all, identified 2.7% and 4.2% fewer proteins and 10.6% and 13.8% fewer precursors than the commercial 1.9 µm columns. Their summed MS1 signal was 21% to 23% lower, as expected from the larger ID and higher flow rate. Considering this lower signal, it is encouraging that the 1.35 µm columns remained within 3% to 4% of the protein identifications achieved with the 50 µm ID columns, highlighting the potential of this material when operated at lower flow.

Having four columns per configuration allowed us to separate injection-to-injection from column-to-column variability (Figure 1F). Repeated injections on the same column were highly reproducible, with a standard deviation of only 0.6% to 1.0% in the number of proteins across all configurations. Variation between columns of the same configuration was two to five times larger (1.2% to 3.8%), and tended to be larger for the 1.5 µm and 1.35 µm columns (2.5% to 3.8%) than for the two 1.9 µm configurations (1.2% to 2.0%), although an estimate from four columns is itself imprecise. The gain in protein identifications with the 1.5 µm beads is thus of the same magnitude as the spread between individual columns of that type, whereas the gain in peak sharpness exceeds the corresponding spread many times over (Figure 1G). Had we tested only one column of each type, our conclusion on protein identifications would have depended on which columns we picked.

Taken together, all four configurations enabled robust identification of ∼6,700 to ∼7,000 proteins from only 250 pg of peptides at 72 SPD using the sensitive method, with smaller beads consistently sharpening the separation by up to 31%, and the 1.5 µm beads providing the deepest coverage. That a markedly sharper separation only translates into a modest gain in identifications is in line with observations at 200 ng27, and extends them to single-cell-level input. At a fixed cycle time, however, narrower peaks are sampled less often. We therefore asked whether the gain in separation affected quantitative precision.

### The 1.5 µm and 1.9 µm columns give similar quantitative precision

Next, we evaluated quantitative precision from the six replicate injections on each column, expressed as the coefficient of variation (CV) of each precursor. To compare all columns on equal terms, we focused on precursors quantified in every injection on all 16 columns of a method (∼17,000 precursors). With the sensitive method, the commercial 1.9 µm columns reached a median precursor CV of 7.8% at the MS2 level, and the 1.5 µm columns matched this with 8.0%, despite their 26% sharper peaks (Figure 2A). The same held true at the MS1 level (9.4% and 9.5%; Figure 2B), and after protein inference both bead types achieved a median CV of 5.2% to 5.3% (Figure 2C). As above, in-house packed and commercial 1.9 µm columns were essentially indistinguishable. The 1.35 µm columns displayed somewhat higher CVs (11.0% for precursors and 7.3% for proteins), possibly due to the lower MS signal at the higher flow rate used for these columns. Indeed, precision closely tracked precursor intensity on all four configurations (Figure 2D). The fast method yielded higher CVs throughout (13.3% to 13.7% for precursors on the 50 µm ID columns), in line with its much shorter injection time and narrower isolation window. Evaluating each column on its larger column-specific set of precursors resulted in increased CVs, as these sets include more low-abundant precursors. Importantly, the 1.35 µm columns remained the least precise with both methods, whereas the 1.9 µm and 1.5 µm columns remained within one percentage point of each other (Supplementary Figure 2A).

We next investigated how many data points per peak were generated by these separations. With both methods cycling through all DIA windows in ∼1 s, the sensitive method sampled each peak 2.9 times per FWHM on the commercial 1.9 µm columns, 2.1 times on the 1.5 µm columns, and 2.0 times on the 1.35 µm columns, whereas the fast method sampled each peak 2.5, 2.0, and 1.7 times, respectively (Figure 2E and Figure 2F). All configurations thus operated below the three to four points per FWHM that are commonly recommended28, 29, prompting us to examine how precision varied with sampling density. We grouped precursors by intensity quartile and by the number of MS2 cycles per FWHM (Figure 2G). Within each intensity quartile, median CVs changed little between 1.5 and 6 cycles per FWHM. For example, in the highest intensity quartile, the median CV ranged from 5.7% to 6.8%, but reached 21.5% for the small subset of precursors sampled at fewer than 1.5 cycles per FWHM. By contrast, between 1.5 and 4 cycles per FWHM, CVs in the lowest intensity quartile were approximately three times those in the highest quartile. At the MS1 level, where sampling was performed every 0.6 s, we observed the same trend (Supplementary Figure 2B).

We next simulated how the timing of the scans relative to the peak apex affects the measured peak area. We sampled Gaussian and tailing peaks once per cycle, varying the timing of the first scan at random. In the absence of noise, scan timing had little effect on peak area above ∼1.5 to 2 points per FWHM. Peak height was still underestimated even at much higher sampling densities (Supplementary Figure 2C). We then included ion counting noise. For each intensity quartile, we estimated how many ions per peak would account for the observed CV if ion counting were the only source of variation. These estimates ranged from ∼30 to ∼280 ions per peak and represent lower bounds. With the simulations calibrated to the observed plateau, the simulated and measured CVs agreed down to ∼1.5 cycles per FWHM (Supplementary Figure 2D). For precursors quantified in all six injections, precision thus depended more on signal intensity than on sampling density over most of the range we tested.

### In-house packed 1.5 µm columns yield slightly more protein identifications in single cells

We next asked whether the modest gain in protein identifications at 250 pg also extended to analysis of individual single cells. To assess this, we packed two sets of three columns with 1.9 µm or 1.5 µm beads, and analyzed a total of 156 single A549 cells prepared using our optimized CellenOne label-free SCP workflow and analyzed by the sensitive nDIA method at 60 SPD, with 74 cells on the 1.9 µm columns and 82 cells on the 1.5 µm columns. Without matching between runs (MBR), we identified a median of 5,764 proteins from ∼48,000 precursors per cell (Figure 3A-C). Enabling MBR among the single cells increased this to 7,144 proteins per cell, and computational co-analysis with 20-cell samples further increased it to 7,364 proteins (Figure 3C-D), with precursors following the same pattern (Figure 3E).

**Figure 3.**
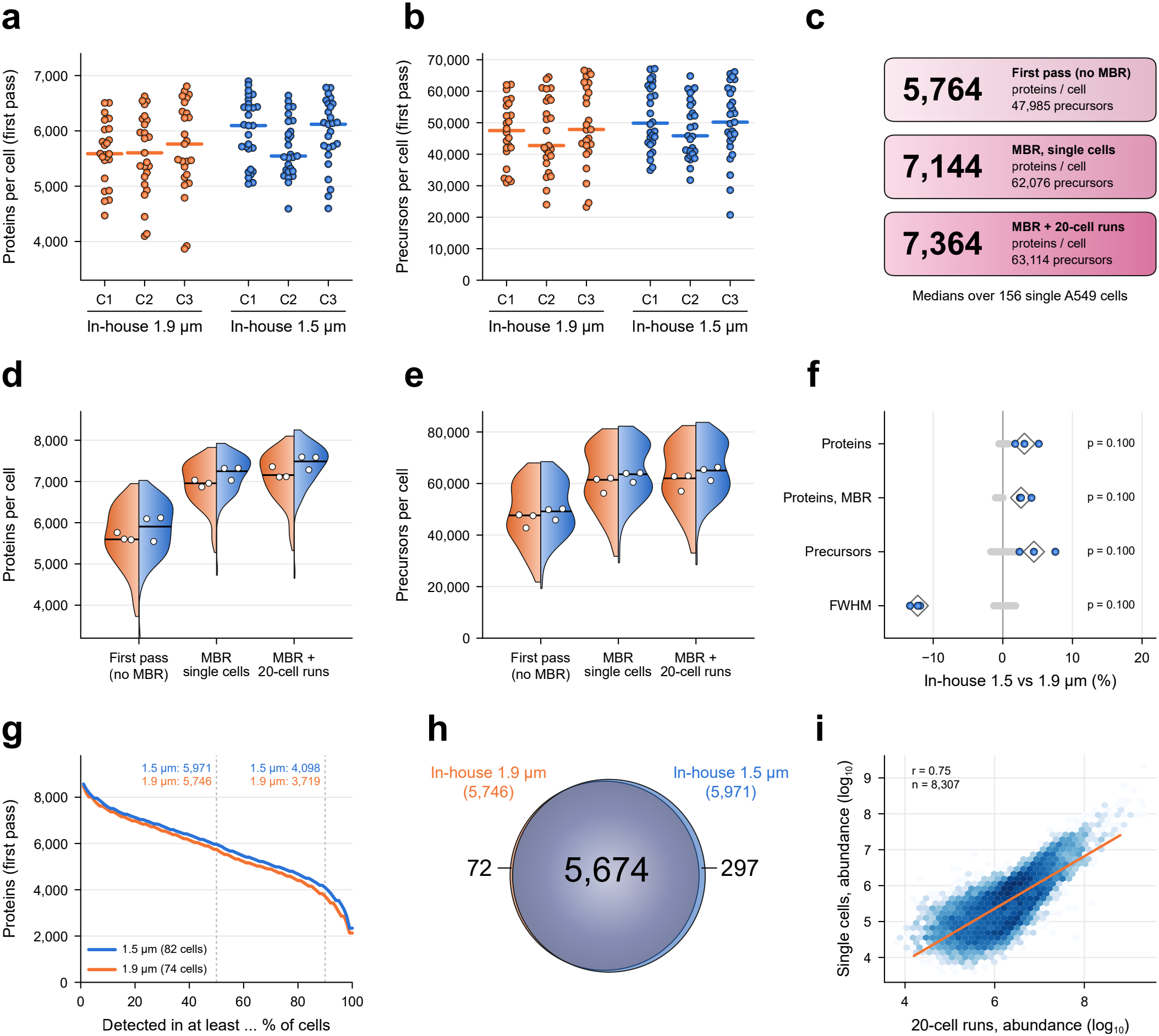
In-house packed 1.5 µm columns yield slightly more protein identifications in single A549 cells. (A) Number of protein-coding genes identified per single cell without matching between runs (MBR), for three in-house packed columns per bead size (“C1” to “C3”). Dots represent individual cells (n = 74 cells for 1.9 µm, n = 82 cells for 1.5 µm), lines represent the median per column. Data analysis using DIA-NN v2.7.0. (B) As **A**, but for precursors. (C) Median number of proteins and precursors per cell across all n = 156 cells, without MBR, with MBR among single cells, and with MBR including 20-cell samples. (D) Distribution of the number of proteins per cell for the three analysis strategies. The left and right halves of each violin represent 1.9 µm and 1.5 µm columns, respectively. Lines represent the median of cells, dots represent the medians of the individual columns. (E) As **D**, but for precursors. (F) Relative difference between the 1.5 µm and the 1.9 µm columns, estimated per column from a linear model on log-transformed cell-level values with sort batch and cell diameter as covariates, and expressed as percentage of the median of the 1.9 µm columns. Dots represent individual 1.5 µm columns, diamonds represent their median, and gray bars the range of the 1.9 µm columns. P values were derived from exact two-sided Wilcoxon rank-sum tests on column-level values (n = 3 versus n = 3 columns, for which P = 0.1 is the lowest attainable value), and were not adjusted for multiple comparisons. (G) Number of proteins detected with gene-specific evidence without MBR in at least the indicated percentage of cells for each bead size. Dashed lines indicate 50% and 90% of cells. (H) Overlap of proteins detected in at least 50% of the cells of each bead size. (I) Protein abundance (median Top3 MS1 area per protein group) in single cells compared to 20-cell samples. Line; linear fit.

Cells analyzed on the 1.5 µm columns reached a median of 5,906 proteins without MBR, compared to 5,596 proteins on the 1.9 µm columns, and peaks were ∼12% sharper (median FWHM of 1.90 s versus 2.18 s; Supplementary Figure 3A). After adjusting for cell diameter and cell sorting batch (Supplementary Figure 3B), we found that the 1.5 µm columns yielded 3.1% more proteins and 4.5% more precursors than the 1.9 µm columns (Figure 3F). All three 1.5 µm columns ranked above all three 1.9 µm columns for both measures (P = 0.10 for each comparison). Without adjustment the overall trend was the same, although one of the 1.5 µm columns did not exceed the 1.9 µm columns in identifications (Supplementary Figure 3C). Notably, the gain in proteins is of the same magnitude as observed at 250 pg of HeLa digest (3.0%), and was obtained with independently packed in-house columns.

With the 1.5 µm columns, we detected 5,971 proteins in at least half of the cells and 4,098 in at least 90% of the cells. This corresponds to 3.9% and 10.2% more proteins, respectively, than with the 1.9 µm columns (Figure 3G). Of the 6,043 proteins that reached the 50% threshold with either bead size, 5,674 (94%) reached it with both (Figure 3H). Proteins that reached this threshold with only one bead size were generally less abundant. We also detected them with the other bead size, albeit less frequently (Supplementary Figure 3D). Cumulative coverage approached ∼8,500 proteins for both bead sizes (Supplementary Figure 3E). Protein abundances measured in single cells correlated well with those measured in 20-cell samples (Pearson r = 0.75; Figure 3I). We also examined blank injections following 20-cell samples. Blank signal ranged from 0.19% to 0.52% of the mean identified signal in 20-cell samples on the same column (median, 0.33%). Even so, we identified a median of ∼1,400 proteins per blank. Of the precursors identified in the blanks, 98% were also detected in 20-cell samples on the same column. Of these shared precursors, 75% fell in the highest abundance decile of the 20-cell samples (Supplementary Figure 3F-I). To limit injection-to-injection carryover into subsequent single-cell runs, we followed each 20-cell sample with a blank injection or a column wash.

### Single-cell proteomes cover more than half of the bulk A549 proteome

To put the depth of our single-cell proteomes into context, we compared them to a deep bulk proteome of A549 cells comprising ∼10,800 proteins34. Proteins we detected in at least half of the single cells covered more than half of the bulk proteome (5,660 and 5,881 proteins with the 1.9 µm and 1.5 µm columns, respectively), with detection closely following bulk abundance (Figure 4A and Supplementary Figure 4A). We next compared our data to two published single-cell proteomics datasets of A549 cells11, 36. We re-analyzed the raw data from Bubis et al. with the same DIA-NN version and identification criteria as we used for our samples, adjusting the library and mass tolerances to their MS acquisition strategy. For Wang et al., we used the published DIA-NN tables. Without MBR, we identified a median of 5,596 to 5,906 proteins per cell, compared to 2,284 and 3,680 proteins for the two sets of cells (66 cells acquired in 2023 and 20 cells acquired in 2024, respectively) from Bubis et al., and 2,409 proteins for Wang et al. (Figure 4B), with a comparable difference when using MBR (Supplementary Figure 4B). The studies also differed in LC-MS instrumentation, throughput, and sample preparation. The comparison therefore reflects the performance of each workflow as a whole. Proteins detected in at least half of our cells covered 53% of the bulk proteome, compared to 33% and 22% for Bubis et al. (2024 set) and Wang et al., respectively, with the additional coverage residing at lower abundance (Figure 4C). Our data contained 92% to 93% of the proteins from either earlier study, and added 2,287 proteins that reached this threshold in neither (Figure 4D). Importantly, 97% of our additional proteins were supported by both mRNA transcript and bulk proteome evidence in A549 cells (Figure 4E), and overall single-cell protein abundances correlated with bulk abundances across the proteome (Pearson r = 0.60; Supplementary Figure 4C).

**Figure 4.**
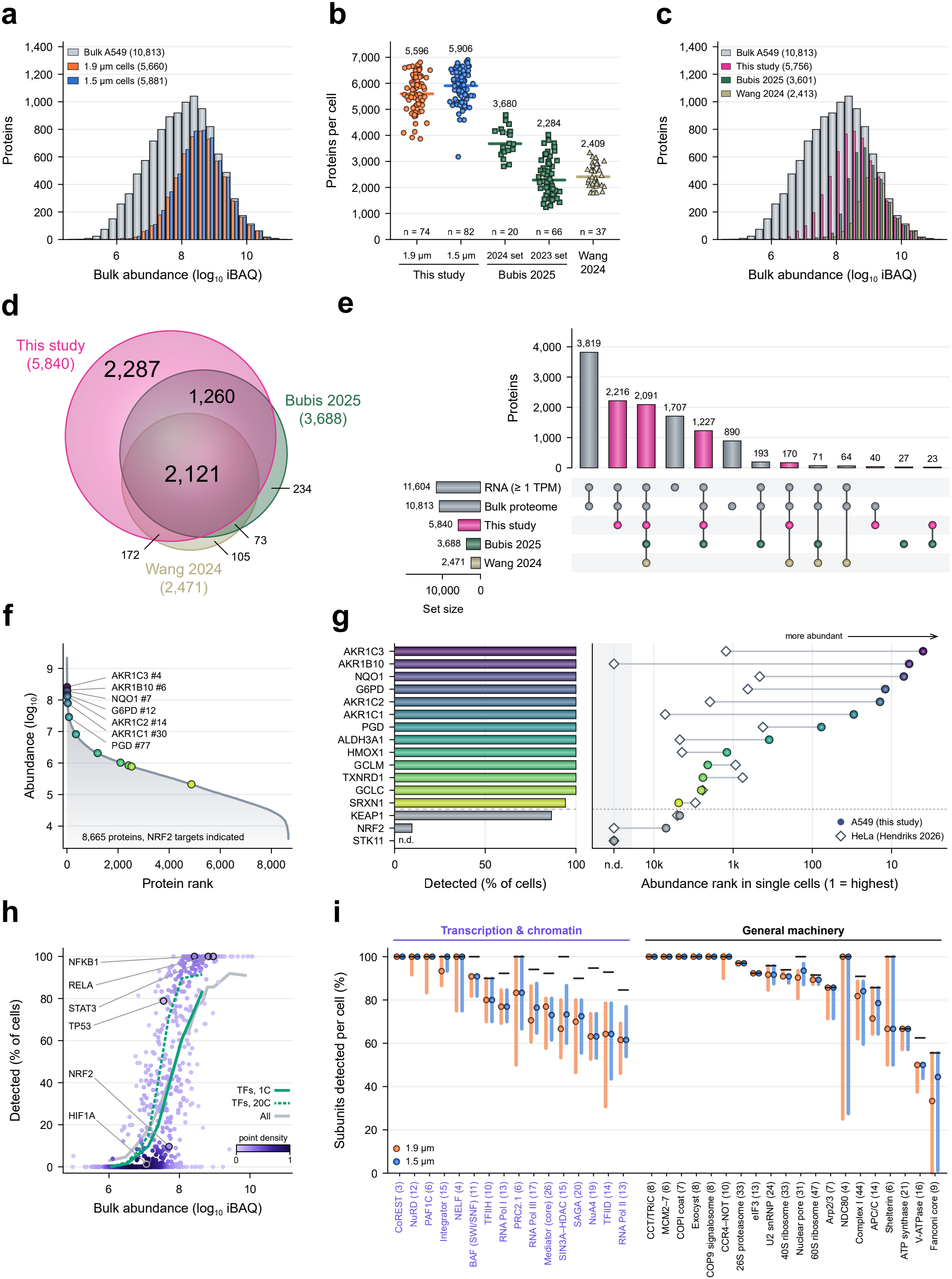
Single-cell proteomes cover more than half of the bulk A549 proteome. (A) Abundance distribution of proteins in a bulk A549 proteome (gray)31, and of those detected in at least 50% of the single cells analyzed with each bead size. “iBAQ”; intensity-based absolute quantification. (B) Number of proteins identified per single A549 cell without MBR in this study, in two sets of cells from Bubis et al., 2025 (re-analyzed with DIA-NN v2.7.0; see Methods), and in Wang et al., 2024 (as reported by the authors). Lines represent medians. (C) As **A**, but for proteins detected in at least 50% of the cells of each study. (D) Overlap of proteins detected in at least 50% of the cells of each study, based on gene-specific peptide evidence. (E) UpSet plot visualization of the datasets from **D** with the A549 transcriptome (at least 1 transcript per million) and the bulk proteome. The 13 largest intersections are shown. (F) Proteins ranked by their abundance in single A549 cells, with NRF2 target genes highlighted. (G) Detection frequency (left) and abundance rank (right) of NRF2 target genes (above the dashed line), and of NRF2 itself (encoded by NFE2L2), its negative regulator KEAP1, and STK11 (below the dashed line), in single A549 cells (dots) compared to single HeLa cells (diamonds)6. “n.d.”; not detected. STK11 is inactivated by a nonsense mutation in A549 cells46, and was not detected in either cell line. Detection and abundance ranks are based on protein groups (see Methods). (H) Detection frequency of transcription factors (TFs) in single cells as a function of abundance in the bulk A549 proteome. Lines represent binned averages for TFs in single cells, TFs in 20-cell samples, and all proteins in single cells. Out of 768 TFs identified in the bulk proteome, 388 were detected in at least one cell, and 195 in at least 50% of cells. (I) Percentage of subunits detected per cell for selected protein complexes, with the number of subunits in parentheses. Dots represent the median cell, bars the 10th to 90th percentile of cells, and lines the 20-cell samples.

This improved single cell A549 proteome depth was also reflected at the level of individual proteins. Notably, A549 cells harbor an inactivating KEAP1 mutation that results in constitutive activation of the NRF2 pathway45. Indeed, three NRF2 targets, AKR1C3, AKR1B10, and NQO1, ranked 4th, 6th, and 7th among the ∼8,700 proteins we quantified in single A549 cells (Figure 4F). Compared to the single HeLa cells that we analyzed previously6, most NRF2 targets ranked considerably higher in A549 cells, and AKR1B10 was detected in every A549 cell but in none of the HeLa cells (Figure 4G). Of the 768 transcription factors identified in the bulk proteome, we detected 388 in at least one single cell, and 195 in at least half of the single cells. The median was 205 transcription factors per cell (Figure 4H). For each protein complex, we calculated the median fraction of subunits detected per cell. Across complexes, the median was 92% for the general cellular machinery and 78% for transcription and chromatin complexes (Figure 4I).

Finally, we asked which cellular functions were better represented at this increased single cell proteome depth compared to the previous A549 single-cell proteomics studies. We grouped the 5,840 proteins detected in at least half of our A549 cells by Reactome pathway class, with one tile per protein (Figure 5A). Proteins that reached this threshold only in our study were found in every class, but were most prevalent in signal transduction (57% of the proteins in this class), transcription (51%), developmental biology (47%), and chromatin organization (46%), and least prevalent in protein localization (12%) and RNA metabolism (25%). Consistently, coverage of the bulk proteome increased for all pathway classes (Figure 5B), and pathways such as death receptor signaling, phosphoinositide metabolism, and chromatin-modifying enzymes were enriched among the additional proteins, whereas translation and rRNA processing were depleted, as these abundant proteins were already well covered previously (Figure 5C). Overall, the additional coverage was most apparent for low-abundance regulatory proteins.

**Figure 5.**
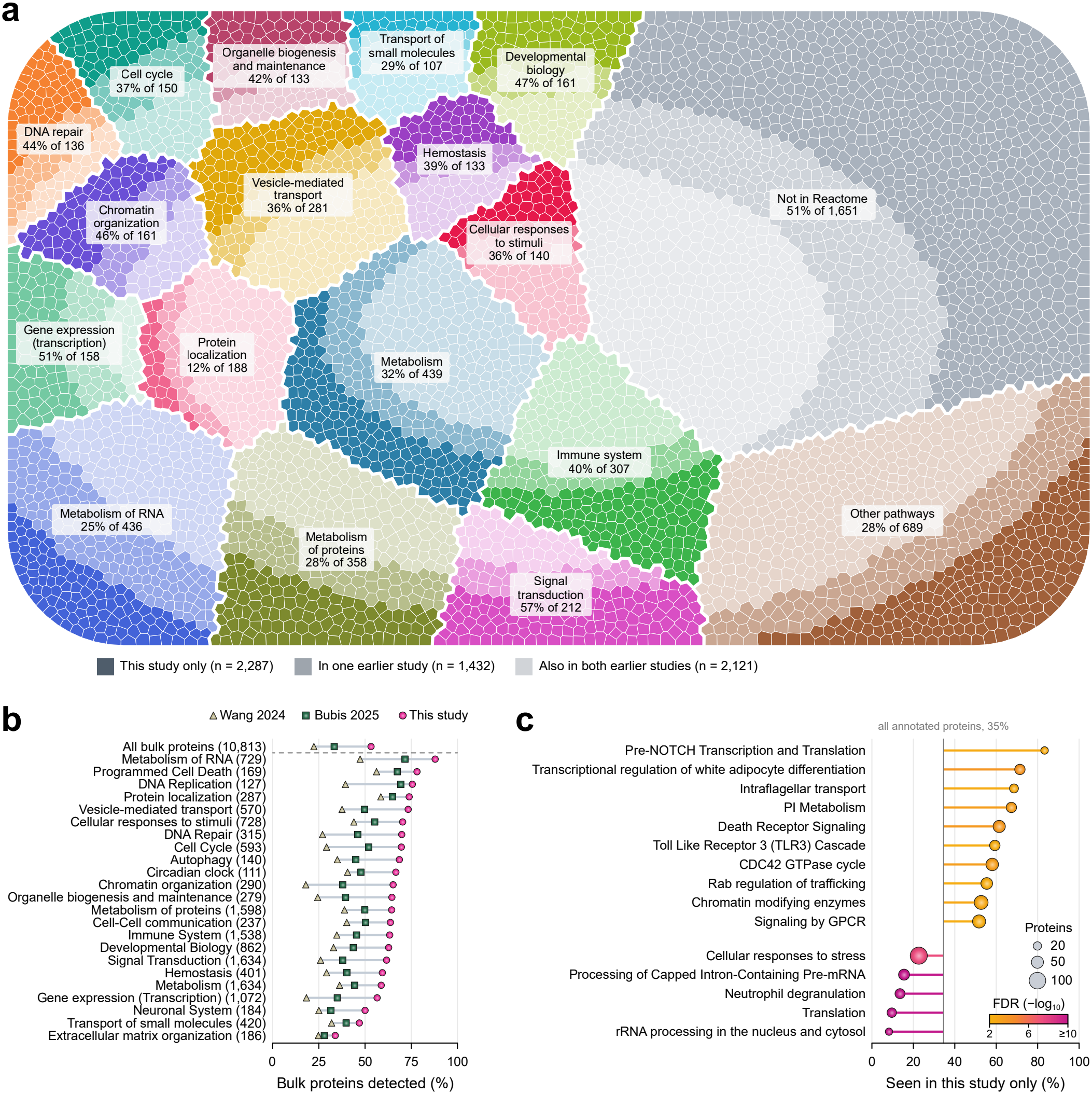
Increased depth extends single-cell proteomics towards low-abundant regulatory proteins. (A) Functional map of the 5,840 proteins detected in at least 50% of the single A549 cells in this study. Each tile represents one protein, and tiles are grouped by Reactome top-level pathway class. Color saturation indicates whether a protein was also detected in at least 50% of the cells in both, one, or none of the earlier studies11, 33. Labels indicate the percentage of proteins in each class that reached the 50% threshold only in this study. Colors of the classes are arbitrary. (B) Percentage of bulk proteome proteins detected in each A549 single cell study, per pathway class, with the number of bulk proteins in parentheses. (C) Reactome pathways enriched (top) or depleted (bottom) among proteins that reached the 50% threshold only in this study. The vertical line shows the corresponding fraction among all 4,189 Reactome-annotated proteins meeting the threshold in this study. Dot size indicates the number of proteins, and color indicates the false discovery rate (FDR) derived from hypergeometric tests with Benjamini-Hochberg correction. All displayed pathways are significant with FDR < 0.01.

## Discussion

In this work, we investigated whether smaller C18 particles in analytical nanoflow LC columns could improve chromatographic separation and proteome coverage in low-input and single-cell proteomics. We included 1.9 µm ReproSil-Pur 120 C18-AQ as a reference, given its widespread use in nanoflow proteomics, and compared it to two stationary phases available with smaller particle sizes, 1.5 µm ReproSil Saphir 100 C18 and 1.35 µm Exsil Mono 100 C18. Although we refer to these materials throughout by their particle size, they also differ in pore size, surface area, and carbon load. Furthermore, the use of smaller particles necessitated adjustments of our LC methodology to accommodate the increased backpressure. We therefore cannot directly attribute the observed differences in chromatographic and proteomic performance to particle size alone. The comparable performance of commercial and in-house packed 50 µm ID columns containing 1.9 µm particles further suggests that laboratories without access to dedicated column-packing equipment can readily implement similar low-input workflows.

The high column backpressure was particularly limiting for the 1.35 µm particles, preventing us from evaluating these in 20 cm columns with a 50 µm ID. Increasing the ID to 75 µm allowed us to operate these columns at backpressures comparable to those of the 50 µm ID columns packed with 1.5 µm particles. However, the resulting increase in column volume prompted us to increase the flow rate during peptide elution from 125 to 250 nL/min to maintain the desired throughput. We previously observed a considerable gain in sensitivity when reducing column ID and flow rate from 75 µm and 250 nL/min to 50 µm and 125 nL/min, respectively6, in agreement with the beneficial effect of lower flow rates on electrospray ionization efficiency18, 20. The lower signal observed here for the 1.35 µm columns may thus, at least in part, be explained by the higher elution flow rate. Interestingly, despite this reduction in MS signal intensity, these columns produced the narrowest chromatographic peaks and identified only ∼4% fewer proteins than the commercial 1.9 µm columns. It would therefore be of interest to evaluate the 1.35 µm material at lower flow rates, particularly for applications where the additional time required for gradient delivery is less of a concern.

An alternative approach to reducing backpressure would be to use shorter analytical columns. Here, we exclusively evaluated 20 cm columns, which in our experience provide a good balance between chromatographic peak capacity and sample throughput. Although shortening the column may come at the expense of peak capacity14, recent work suggests that this has relatively little impact on proteome coverage under high-speed DIA conditions27. Of particular relevance, the authors evaluated 1.35 µm Exsil Mono columns ranging from 4 to 12 cm in length using 100 pg to 50 ng of K562 digest. Even at the lowest sample amounts, a modest reduction in identifications was primarily observed for the shortest, 4 cm column. Similarly, short columns packed with nonporous sub-2 µm C18 particles have recently been shown to provide efficient peptide separation and competitive proteome coverage under high-throughput DIA conditions26. It would be interesting to investigate whether the increased separation efficiency of smaller particles could compensate for a reduction in column length, thereby facilitating their use in narrower columns at lower flow rates.

We likewise observed that considerable improvements in chromatographic separation translated into relatively modest gains in proteome coverage. With our sensitive DIA method, the 1.5 µm columns produced 26% narrower peaks and increased peak capacity by 19%, yet identified only ∼3% more proteins than the commercial 1.9 µm columns. A similar discrepancy between gains in peak capacity and peptide identifications has previously been observed when increasing column and gradient lengths14. At the sensitivity achieved here, many peptides may already be readily detectable on the 1.9 µm columns, with the increased peak heights expected from narrower elution profiles primarily benefiting peptides close to the limit of detection. Furthermore, additional precursor identifications may originate from proteins already identified through other peptides. Indeed, with our fast DIA method, the 1.5 µm columns identified 6% more precursors, whereas the gain in protein identifications remained at ∼3%. This is also in line with our previous observation that maximizing the number of precursor identifications does not necessarily maximize protein identifications at low input6.

An important consideration when improving chromatographic separation is the resulting reduction in the number of data points across each peak. In short-gradient DIA experiments, substantially fewer data points per peak than commonly recommended have been shown to suffice for precise protein quantification30. Moreover, recent work demonstrated that minimizing post-column dead volume improved quantitative precision in low-input proteomics, despite the resulting narrower peaks being sampled less frequently31. Here, we observed relatively little dependence of precursor-level quantitative precision on sampling density down to approximately 1.5 MS2 cycles per FWHM. Within this range, precursor intensity had a considerably larger influence on precision. Importantly, however, our analysis was restricted to precursors quantified in all six replicate injections on a given column. Precursors for which insufficient sampling compromises consistent identification or quantification would consequently be excluded from this analysis. This distinction may be particularly relevant for low-abundance peptides, for which reduced chromatographic sampling has been shown to adversely affect the limit of quantification32.

We performed our comparisons at throughputs of 60–72 SPD. In previous work, we extended our direct injection methodology to 150 SPD for 250 pg of HeLa digest and 115 SPD for single HeLa cells, and achieved up to 240 SPD using a trap-and-elute configuration6. In those experiments, shortening the analytical gradient from 15 to 9, 7, and 5.3 min for 250 pg of HeLa digest on 1.9 µm columns reduced the mean number of data points per FWHM from 2.43 to 2.13, 2.03, and 1.95, respectively. Although these methods also differed in gradient steepness and flow rate, they illustrate the relatively limited room for further peak narrowing at higher throughputs. A reduction in peak width comparable to that observed here for the 1.5 µm particles could bring an increasing fraction of precursors below the sampling density at which we observed a deterioration in quantitative precision. With sufficiently narrow peaks, the timing of individual MS2 scans relative to the peak apex may also become increasingly important for successful peptide identification. Shorter DIA cycle times could be achieved by further restricting the precursor mass range or reducing the maximum injection time per isolation window. However, either approach could compromise proteome coverage or sensitivity, particularly at single-cell input levels. Further increases in MS acquisition speed and sensitivity may thus be particularly beneficial when combining high-throughput gradients with analytical LC columns packed with smaller particles.

In single A549 cells, we observed a modest increase in protein and precursor identifications with the 1.5 µm columns, comparable in magnitude to that observed using 250 pg of HeLa digest. Although all three 1.5 µm columns outperformed the three 1.9 µm columns after adjustment for cell diameter and sorting batch, the lowest attainable P value with three replicate columns per condition was 0.1. Indeed, our experiments at 250 pg demonstrated that variation between individual columns can be of a similar magnitude to the gain in protein identifications obtained by changing the stationary phase. We occasionally observed lower identification rates even for columns with highly comparable chromatographic peak widths. Differences in packing quality, emitter geometry, or electrospray stability may contribute to this variability, although we cannot exclude contributions from other aspects of the LC-MS setup. These observations highlight the importance of evaluating multiple independently packed columns when comparing stationary phases, particularly when the expected differences in proteome coverage are relatively small.

Interestingly, the benefit of the 1.5 µm columns became more apparent when considering how consistently individual proteins were identified across cells. While the adjusted number of protein identifications per cell increased by ∼3%, we observed a ∼10% increase in the number of proteins detected in at least 90% of cells when pooling cells by column type, from 3,719 to 4,098 proteins without MBR. One possible explanation is that improved chromatographic separation facilitates more consistent detection of low-abundance peptides that are otherwise identified sporadically. Missing values remain a considerable challenge in single-cell proteomics, particularly for the comparison of protein abundances across cells and cell populations46, 47. Even modest gains in proteome depth may thus be worthwhile if they increase the number of proteins that can be consistently quantified across individual cells.

Beyond the comparison of analytical columns, we achieved considerable proteome depth from individual A549 cells. Without MBR, we detected 2,287 proteins in at least half of the analyzed cells that did not reach this detection frequency in either of two previous single-cell proteomics studies of A549 cells11, 36. The additional coverage extended to numerous regulatory proteins involved in signal transduction, transcription, and chromatin organization. Transcription factors (TFs) are generally expressed at much lower levels than structural, metabolic, or ribosomal proteins, often lower by several orders of magnitude in cellular copy number. They are therefore often underrepresented in single-cell proteomics. Of the 768 transcription factors previously identified in the bulk A549 proteome34, we detected 388 across single cells, with a median of 205 per cell. Differences in sample preparation, instrumentation, acquisition methodology, and throughput between studies likely all contribute to the observed differences in proteome coverage. Nevertheless, the routine detection of hundreds of transcription factors in individual cells illustrates the potential of high-sensitivity single-cell proteomics for investigating cellular regulation at the protein level.

## CONCLUSIONS

In this study, we evaluated three C18 stationary phases for low-input proteomics on an Orbitrap Astral Zoom mass spectrometer and subsequently compared two of these in single-cell proteomics. Compared to conventional 1.9 µm particles, the 1.5 µm particles yielded substantially narrower chromatographic peaks and modest gains in proteome coverage. Importantly, quantitative precision remained comparable despite sampling chromatographic peaks at approximately two MS2 cycles per FWHM. In single A549 cells, the benefit of the 1.5 µm columns was particularly apparent when considering proteins consistently detected across single cells. At a throughput of ∼60 SPD and without match-between-runs, we detected 53% of the bulk A549 proteome in at least half of the analyzed cells, with a median of 205 transcription factors detected per cell. Our findings suggest that, where backpressure permits, the use of 1.5 µm particles may be particularly beneficial for single-cell proteomics applications requiring both high proteome coverage and consistent detection of proteins across individual cells.

## DATA AVAILABILITY

The mass spectrometry RAW files and associated DIA-NN search results have been submitted to the ProteomeXchange Consortium via the PRIDE partner repository48. Repository validation is currently pending, and the dataset identifier will be provided upon completion of the submission process. Data analysis scripts and reference datasets are available at Zenodo (10.5281/zenodo.25500934).

## SUPPORTING INFORMATION

Supplementary Figures S1-S4 covering chromatographic performance, quantitative precision, column characterization, and single-cell proteome coverage (PDF).

Source data underlying all main and supplementary figures (ZIP).

## ACKNOWLEDGEMENTS

We would like to thank members of the NNF-CPR Mass Spectrometry Platform for instrument support and technical assistance. Claude (Anthropic) assisted with data analysis scripts, visualization, and editing. ChatGPT (OpenAI) assisted with script verification, code compatibility, and editing. All AI-assisted content was reviewed and edited by the authors, who take full responsibility for the content of this manuscript.

## AUTHOR CONTRIBUTIONS

I.A.H. and S.C.B-L. designed the proteomics experiments, prepared samples, performed proteomics experiments, analyzed the resulting data, orchestrated data visualization, and prepared the first draft of the manuscript. J.V.O supervised the project. All authors read, edited, and approved the final version of the manuscript.

