## Supplementary figures for "Exploring the limits of C18 particle size for enhancing chromatographic performance and proteome coverage in single-cell proteomics"

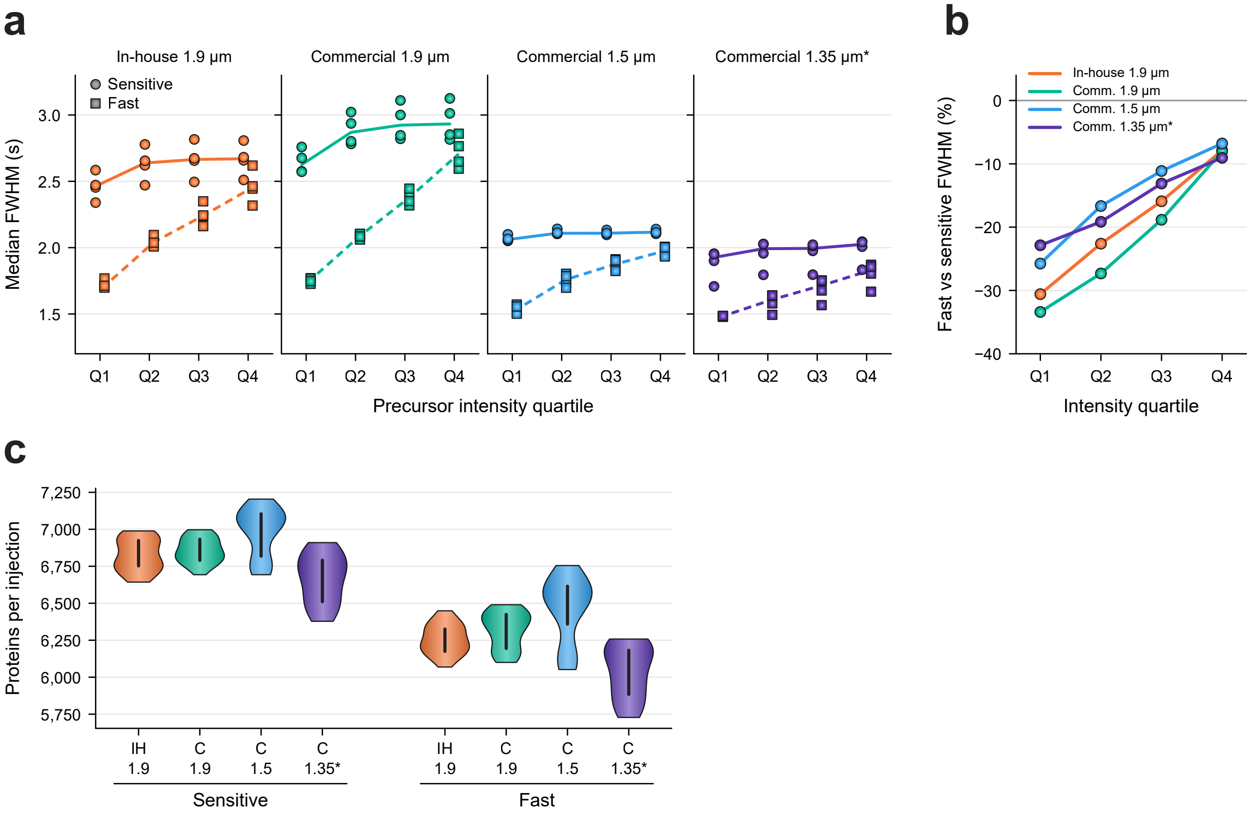


**SUPPLEMENTARY FIGURE 1**

**Supplementary Figure 1. The fast DIA method reports narrower peaks for low-abundance precursors.** (A) Median FWHM of identical precursors measured with the sensitive (circles, solid lines) and fast (squares, dashed lines) method on the same column, stratified by precursor intensity quartile as determined with the sensitive method; Q1 is the lowest intensity quartile. Precursors were required to be identified in at least four out of six injections with both methods. Dots represent individual columns, lines represent the median of $n = 4$ columns. Asterisk; 75 µm ID. (B) As **A**, but showing the relative difference in FWHM between the fast and the sensitive method. (C) Number of protein-coding genes identified per injection, visualized as violin plots of all $n = 24$ injections per configuration and method. “Sensitive”; 425–625 m/z, 4 Th windows, 17.5 ms injection time, “Fast”; 350–850 m/z, 2 Th windows, 2 ms injection time. “IH”; in-house column, “C”; commercial column.

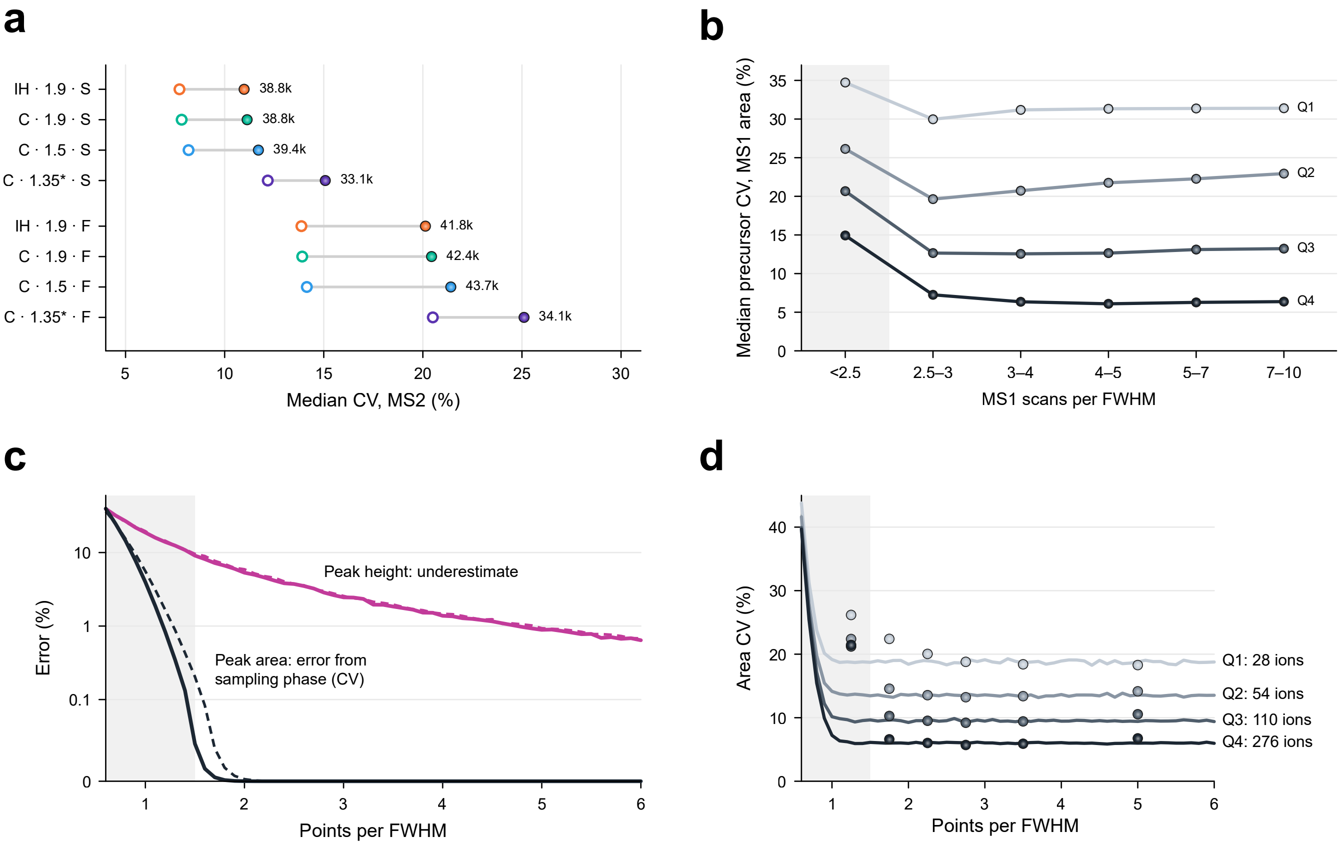


**SUPPLEMENTARY FIGURE 2**

**Supplementary Figure 2. Precursor intensity and sampling density in relation to quantitative precision.** (A) Median precursor CV at the MS2 level for precursors quantified on all 16 columns of a method (open circles) and for precursors quantified on the respective column (filled circles), with the number of precursors per column indicated. “S”; sensitive method, “F”; fast method. “IH”; in-house column, “C”; commercial column. Asterisk; 75 µm ID. (B) Median precursor CV at the MS1 level as a function of the number of MS1 scans per FWHM, stratified by within-column precursor intensity quartile. Data from the 50 µm ID columns. (C) Simulated effect of sampling density on peak area and peak height in the absence of noise, for Gaussian (solid lines) and tailing (dashed lines) peaks. (D) CV of the peak area as a function of sampling density. Lines represent a simulation that includes ion statistics, with the number of ions per peak set to the value that would explain the observed precision of each intensity quartile. For each intensity quartile we used $1/CV^2$, where CV is the median of the bin-specific median CVs at ≥1.5 cycles per FWHM. These estimates give lower bounds on the number of ions contributing to quantification. Dots represent the observed median precursor CVs at the MS2 level (sensitive method, 50 µm ID columns).

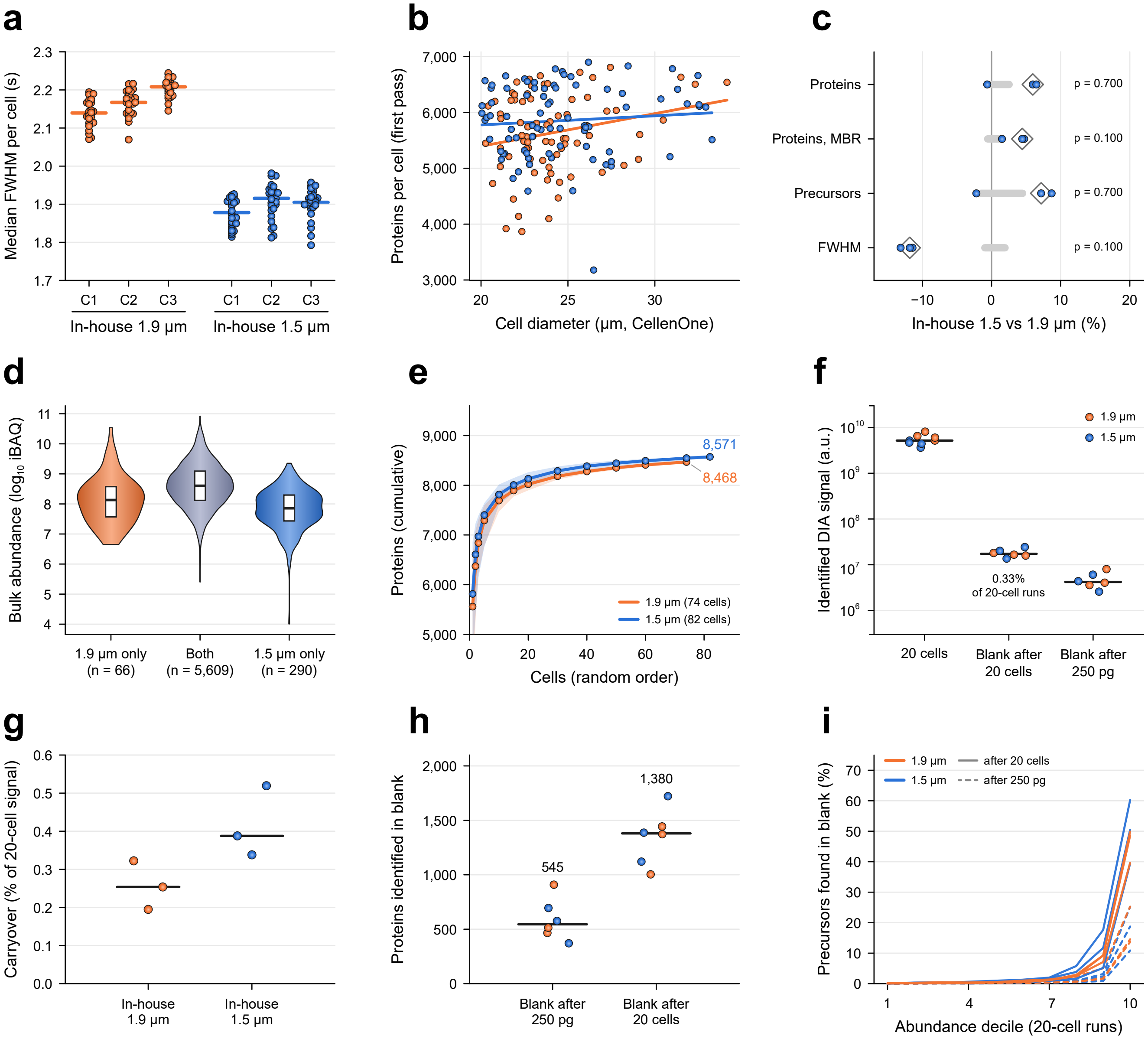


**SUPPLEMENTARY FIGURE 3**

**Supplementary Figure 3. Characterization of in-house packed columns for single-cell proteomics.** (A) Median FWHM per single cell, for each in-house packed column. Lines represent the median per column. (B) Number of proteins identified per cell without MBR as a function of cell diameter. Lines represent linear fits per bead size. (C) Relative difference between the 1.5 µm and the 1.9 µm columns, expressed as percentage of the median of the 1.9 µm columns. Dots represent individual 1.5 µm columns, diamonds represent their median, and gray bars the range of the 1.9 µm columns. P values were derived from exact two-sided Wilcoxon rank-sum tests on column-level values ($n = 3$ versus $n = 3$ columns, for which $P = 0.1$ is the lowest attainable value), and were not adjusted for multiple comparisons. (D) Bulk abundance of proteins that reached the 50% detection threshold with both bead sizes or with only one. (E) Cumulative number of proteins detected with gene-specific evidence as a function of the number of cells analyzed, averaged over 50 random orders. (F) Identified DIA signal in 20-cell samples, in blank injections following 20-cell samples, and in blank injections following 250 pg of HeLa digest ($n = 6$ columns). Lines represent medians. (G) Identified signal in blank injections following 20-cell samples, expressed as percentage of the 20-cell samples analyzed on the same column. (H) Number of proteins identified in blank injections. (I) Percentage of precursors from the 20-cell samples that were also identified in the subsequent blank injection, as a function of their abundance decile in the 20-cell samples.

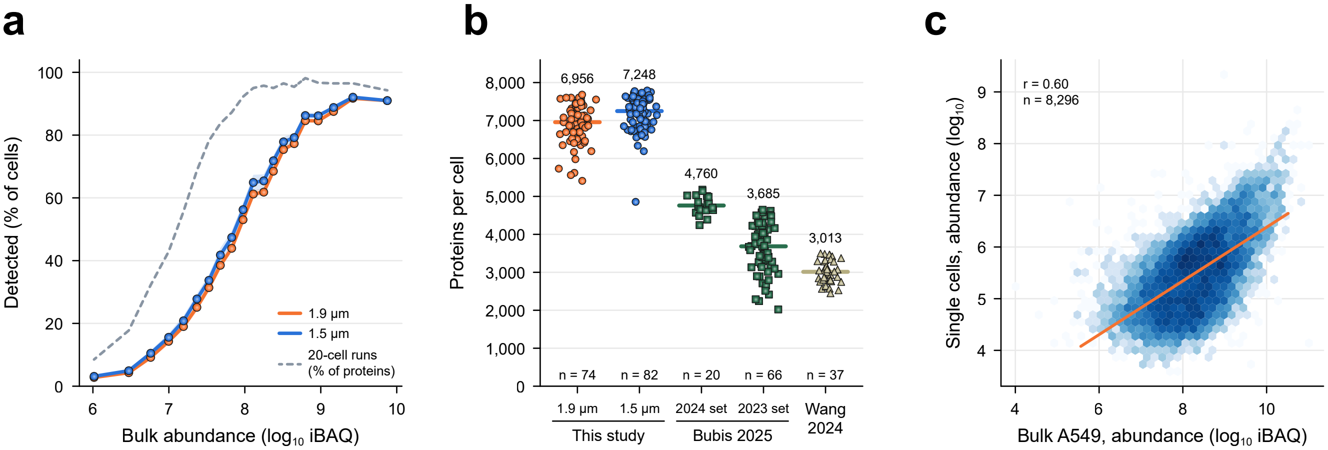


**SUPPLEMENTARY FIGURE 4**

**Supplementary Figure 4. Single-cell proteome depth relative to the bulk proteome and earlier studies.** (A) Percentage of cells in which bulk A549 proteins were detected, as a function of bulk abundance. Dashed line; percentage of proteins detected in 20-cell samples. (B) Number of proteins identified per single A549 cell with MBR in this study, in two sets of cells from Bubis et al., 2025 (re-analyzed with DIA-NN v2.7.0; see Methods), and in Wang et al., 2024 (as reported by the authors). Lines represent medians. (C) Protein abundance in single cells compared to the bulk A549 proteome. Line; linear fit.
